# New Insights into the Effects of Peacock Eye Disease Severity and Chemical Control on Olive Yield

**DOI:** 10.64898/2026.12.21.775758

**Authors:** David Ezra, Yotam Gilat, David Ygzao, Arnon Dag, Dani Shtienberg

**Author notes:** Corresponding author: DE.

## Abstract

Peacock eye disease, caused by *Venturia oleaginea*, is a widespread foliar disease of olive that can cause premature defoliation and potentially substantial yield losses. However, its quantitative effects on olive productivity, particularly in relation to alternate bearing, remain poorly understood. This study investigated the effects of disease severity and its chemical control on olive fruit and oil yields, and the relationship between disease-induced leaf loss and yield. Seven field experiments were conducted over four growing seasons (2022/3–2025/6) at two locations in Israel in commercial orchards of the highly susceptible local olive cultivar, Souri. The effects of fungicide applications over consecutive growing seasons were evaluated, while complementary leaf-removal experiments were conducted to simulate disease-induced defoliation at different stages of fruit development. Fungicide applications significantly reduced disease-associated leaf loss and increased fruit yield, although the magnitude of the yield response depended strongly on alternate bearing. The yield benefit of disease control was primarily attributable to an increased number of fruits per tree, rather than increased individual fruit weight. Oil content per fruit was not significantly affected by disease control, and consequently, changes in oil yield closely followed those in fruit yield. Leaf removal at mid-flowering reproduced the yield responses observed in disease-affected trees, indicating that the period between flowering and pit hardening represents a critical window during which defoliation reduces fruit retention and final yield. Based on these findings, we developed a statistically significant damage function (*P* = 1.6 × 10⁻⁸; *R²* = 0.585) that incorporates both disease-induced leaf loss and alternate bearing to quantify yield losses attributable to peacock eye disease. Estimated relative yield reductions ranged from less than 5% under mild disease pressure during OFF years to more than 70% under severe disease pressure during ON years. These findings provide a quantitative framework for assessing disease-associated yield losses and highlight the importance of sustained, multi-season disease management for maintaining olive productivity.

## Introduction

Olive (*Olea europaea* L.) is one of the most important agricultural crops in the Mediterranean region, covering approximately 11 million hectares worldwide, of which more than 90% are located in the Mediterranean Basin (FAOSTAT, 2022; [Frage et al., 2021]). Crop production is determined by a sequence of reproductive and developmental processes, extending from flower bud induction and inflorescence formation to flowering, fruit set, fruit growth and ripening (Sanz-Cortés et al., 2002). Olive fruit development generally extends over approximately 4 to 5 months and follows a double-sigmoid growth pattern, comprising several physiologically distinct phases (Bianco et al., 2013; Rosati et al., 2023). Following fertilization and fruit set, the initial phase is characterized by intense cell division and embryo development, accompanied by rapid growth of the developing drupe. During the subsequent seed-development phase, growth is particularly associated with endocarp development. This is followed by endocarp lignification and pit hardening, a period in which overall fruit growth temporarily slows down. Thereafter, a second major phase of fruit growth takes place, predominantly through cell expansion in the mesocarp, accompanied by substantial accumulation of oil. The final ripening phase involves changes in fruit pigmentation, texture and biochemical composition, including further modifications in oil and phenolic compounds (Bianco et al., 2013; Rosati et al., 2023). Consequently, final yield is determined not only by the number of fruits retained by the tree but also by their individual size and composition (oil content). These two components are influenced by cultivar characteristics and environmental conditions, as well as by the availability of assimilates during the different stages of fruit development and biotic factors (Rosati et al., 2023).

A characteristic feature of olive production is alternate bearing, whereby a year of abundant fruit production (an ON year) is frequently followed by a year of substantially reduced production (an OFF year). This phenomenon results primarily from the negative effect of a heavy fruit load on vegetative growth and on the reproductive potential of the following season. Since olive inflorescences develop from axillary buds on shoots formed during the previous growing season, a heavy crop load can reduce the formation and development of new shoots, thereby decreasing the number of potential flowering sites. In addition, developing fruits and seeds are thought to exert inhibitory effects on floral induction in the buds, partly through hormonal signaling mechanisms, thus reducing flowering in the subsequent spring (Dag et al., 2010; Haim et al., 2021; Wechsler et al., 2022). Environmental factors, particularly winter chilling, water availability and nutritional status, further influence floral induction and may enhance or moderate the intensity of alternate bearing (Lavee, 2015; Wechsler et al., 2022). The resulting fluctuations in flowering intensity and fruit set affect not only total yield but potentially also the distribution of assimilates among the remaining fruits, thereby influencing individual fruit weight (Dag et al., 2009). Thus, the evaluation of factors affecting olive productivity requires consideration of both within-season fruit development and the carry-over effects of crop load from one season to the next.

Olive leaf spot, commonly known as peacock spot or peacock’s eye disease, is caused by the ascomycetous fungus *Venturia oleaginea* (Castagne) Rossman & Crous, formerly known as *Spilocaea oleagina* or *Fusicladium oleagineum*. The disease was first described in France in 1845 and is now widespread throughout the Mediterranean basin and virtually all olive-growing regions worldwide (Buonaurio et al., 2023). The pathogen primarily infects leaves, although infections may also occur on petioles, young shoots, fruit pedicels, and occasionally on the fruits themselves. The characteristic symptoms are circular, initially inconspicuous, brownish-green lesions on the upper leaf surface, which gradually develop into dark olive-green to black spots, often displaying concentric rings and surrounded by yellow chlorotic halos. Under severe infection conditions, lesions may coalesce, resulting in extensive chlorosis and premature leaf abscission. Disease development and leaf abscission is particularly pronounced in the lower and inner parts of the canopy, where the duration of leaf wetness is generally longer (Ygzao et al. 2026a). We recently reported two distinct episodes of peacock eye development. The first occurs in late autumn to early winter and results from infections that took place during the spring of the preceding growing season. The second episode, occurring in spring and early summer, results from infections that took place in the autumn and early winter of the current season. Notably, leaf abscission occurs predominantly during the second disease episode. The peak of the second disease episode coincides with the transition from flowering to the onset of fruit set (Yagzo et al., 2026c).

Accurately quantifying the impact of plant diseases on crop yield, as well as identifying the critical stages of crop development during which disease occurrence affects yield component formation, is essential for understanding disease-induced yield losses, improving disease management strategies, and optimizing crop productivity. The detrimental effects of peacock’s eye disease on olive productivity, especially in the highly susceptible cultivars, have long been recognized. Yield losses are commonly estimated at 20–30% of the attainable yield (e.g., Graniti, 1993; Buonaurio et al., 2023; Almadi et al., 2024). However, this estimate is based on values reported in the literature many decades ago (Wilson and Miller, 1949), rather than on direct experimental measurements.

Repeated peacock’s eye disease infections can cause extensive leaf abscission, reduced vegetative growth, and dieback of defoliated branches (Graniti, 1993; Issa et al., 2019; Agosteo and Schena, 2023; Buonaurio et al., 2023). Premature leaf abscission is considered the primary mechanism through which the disease affects crop productivity. The resulting reduction in functional leaf area decreases the photosynthetic capacity of the tree and limits the availability of assimilates required for reproductive development. Leaf abscission during the preceding growing season may impair flower bud differentiation, whereas leaf abscission during the current growing season may adversely affect inflorescence development, subsequent fruit set and fruit growth. Consequently, the disease may affect both major components of olive yield: the number of fruits produced and their individual growth and development. Severe infections may also have carry-over effects on productivity in the following growing season through reduced shoot development and flowering, thereby contributing to long-term reductions in tree productivity (Mungianu et al., 2002; Issa et al., 2019; Agosteo and Schena, 2023; Almadi et al., 2024).

Surprisingly, relatively few studies have quantified the effects of peacock’s eye disease on olive yield and its components, or examined the relationships between disease severity and reproductive development or final yield (MacDonald et al., 2000; Issa et al., 2019; Almadi et al., 2024). One of the earliest field investigations addressing these relationships was conducted over five consecutive years (1994–1998) by Mungianu et al. (2002) who compared trees naturally exposed to the disease with trees protected by fungicide applications. Premature defoliation was associated with substantial reductions in flower bud differentiation and fruit set, demonstrating that disease-induced defoliation can considerably reduce the reproductive potential of olive trees. Issa et al. (2019) and, more recently, Almadi et al. (2024) quantified the relationships between disease-induced defoliation and several reproductive parameters, including inflorescence length, inflorescence dry weight, fruit set, and yield. They demonstrated that these key components of olive productivity declined linearly with increasing levels of disease-induced leaf defoliation. By contrast, evidence for a direct effect of the disease on individual fruit weight remains limited. Nevertheless, the potential influence of alternate bearing on the relationship between disease severity and yield has not been investigated in these studies.

The assessment of crop losses caused by plant diseases requires a distinction between two fundamentally different approaches. The first is the estimation of the yield benefit resulting from disease control, based on comparisons between plots treated with fungicides and untreated plots. The difference in yield between these treatments represents the additional yield obtained as a result of the application of the fungicide. Thus, it measures the contribution of the chemical treatment under the specific experimental conditions rather than the actual yield loss attributable to the disease. This distinction is important because disease control may be incomplete, fungicide efficacy may vary during the growing season (Dalla Lana et al., 2018), and treatments may affect factors other than the target disease. Consequently, the difference between treated and untreated plots cannot necessarily be interpreted as the accurate total yield loss caused by the disease.

The second approach involves the direct estimation of yield losses through the quantitative relationship between disease intensity and crop yield, commonly referred to as a damage function or disease–yield relationship. This approach aims to quantify the expected reduction in yield associated with a given level of disease severity, while accounting, where possible, for the timing and duration of disease development. Unlike comparisons between fungicide-treated and untreated plots, yield loss functions can provide estimates of losses across a range of disease intensities and can potentially be used to predict yield losses under different disease scenarios. However, their reliability depends on the extent to which the observed relationship reflects the causal effect of the disease rather than the influence of other factors that simultaneously affect disease development and crop yield (Waggoner and Berger, 1987; Gaunt, 1995; Savary et al., 2006; Savary and Willocquet, 2020).

Several approaches have been developed to quantify the relationship between disease intensity and yield loss in agricultural crops. These approaches differ primarily in the number and timing of disease assessments used to characterize disease development during the growing season. The main approaches include single-point (critical-point) models, multiple-point models, and models based on the area under the disease progress curve (AUDPC). More complex approaches include mechanistic and simulation models, which attempt to describe the processes linking disease development, host growth, and yield formation (James, 1974; Waggoner and Berger, 1987; Nutter et al., 1991; Gaunt, 1995; Savary et al., 2006; Stevenson and Bowen, 2017; Savary and Willocquet, 2020).

Olive peacock’s eye disease was first described more than 180 years ago (Buonaurio et al., 2023). Since then, substantial knowledge has accumulated regarding the causal pathogen, its biology, epidemiology, and management. Nevertheless, as noted above and in previous studies (MacDonald et al., 2000; Issa et al., 2019; Almadi et al., 2024), significant gaps remain in our understanding of the effects of this disease on olive production and yield formation. In particular, experimental evidence remains limited regarding the extent to which fungicide applications improve individual yield components and final yield, as well as the quantitative relationship between disease severity and fruit yield. Furthermore, to the best of our knowledge, no previous studies have systematically evaluated the efficacy of different fungicide spray regimes across multiple consecutive growing seasons; quantified the effects of fungicide applications on oil yield; investigated how disease-induced leaf loss affects the dynamics of yield component accumulation; or examined the extent to which alternate-bearing patterns influence disease-associated yield losses. These knowledge gaps raise two fundamental questions: Why have these aspects remained largely unexplored despite decades of research on this pathosystem? And, more importantly, how could addressing these gaps contribute to improving disease management?

The overarching objective of the present study was to provide experimental evidence to address existing knowledge gaps regarding the effects of peacock’s eye disease on olive fruit production and yield formation. The specific objectives were to: (1) determine the effects of fungicide applications for the control of peacock’s eye disease on fruit and oil yields and their respective components; (2) investigate the effects of leaf removal at different times during the growing season on fruit yield and its components; and (3) quantify the relationship between disease severity and olive fruit yield. In addition, we examined the extent to which alternate-bearing patterns influence disease-associated yield losses.

The present study builds on our previous research, which investigated the etiology and development of the disease (Yagzo et al., 2026a; 2026c) and evaluated fungicide application strategies (Yagzo et al., 2026b). These studies also provided the foundation for the development of PedMan (Peacock Eye Disease Manager), a decision support system that uses environmental variables to predict infection events and optimize the timing of fungicide applications. The system was evaluated through 33 field experiments and field observations, and its recommendations were found to be reliable (Gilat et al., 2027a; 2027b).

## Materials and Methods

### The effects of fungicide application against peacock eye disease on yield and its components

#### Experimental sites

The effects of fungicide applications for the control of peacock eye disease on yield and its components were evaluated in seven experiments conducted over four growing seasons (2022/3–2025/6) at two locations. Four experiments were conducted at Kfar Kish (32.667857° N, 35.465225° E), in the Lower Galilee Mountains, and three at Haruvit (31.751613° N, 34.856304° E), in the Inner Coastal Plains. The experiments were conducted in commercial intensive-irrigated olive groves planted with the highly susceptible cv. Souri, in which trees were severely infected with peacock eye disease. At both locations, the trees were more than 30 years old and planted at spacings of 6–7 m within rows and 7 m between rows. Throughout the experimental period, cultural practices, including irrigation, fertilization, pruning, insect and weed control, and harvesting, were carried out by the growers in accordance with the recommendations of the Israeli Extension Service.

#### Experimental procedures and treatments

Detailed descriptions of the experimental procedures and treatments have been provided in our previous publications (Gilat et al., 2027a; Ygzao et al., 2026b). The present report includes only the information relevant to the current study. The experiments included two or four of the following treatments, representing combinations of fungicide application in the previous and current growing seasons: (i) **Control–Control:** trees were not sprayed with fungicides against *V. oleaginea* in either the previous or the current growing season. (ii) **Control–Sprayed:** trees were not sprayed with fungicides in the previous growing season but were sprayed in the current growing season. (iii) **Sprayed–Control:** trees were sprayed with fungicides in the previous growing season but not in the current growing season; and (iv) **Sprayed–Sprayed:** trees were sprayed with fungicides in both the previous and the current growing seasons.

One or two fungicide applications were made in each treatment during the autumn (November or December) of each growing season. The exact application dates are reported in our previous publications (Gilat et al., 2027a; Ygzao et al., 2026b). The experiments at Kfar Kish were arranged in a randomized complete block design, whereas those at Haruvit followed a completely randomized design. Each treatment was replicated four to five times, with each replicate consisting of a single tree.

The fungicides used were Skipper (difenoconazole, 250 g/L EC), manufactured and distributed in Israel by Tapazol Chemical Works Ltd. (Beit Shemesh, Israel), and Nechostan (copper, 190 g/L, as 340 g/L tribasic copper sulfate), manufactured by Nufarm and distributed in Israel by Adama-Agan (Ashdod, Israel). Both fungicides are registered in Israel for the management of peacock eye disease and are commonly used by olive growers. They were applied as a tank mixture at concentrations of 0.06% and 0.3% (v/v), respectively. Applications were made using a handgun sprayer, at a spray volume of 15 L per tree.

#### Disease evaluation and effects of the treatments on leaf abscission

Peacock eye disease affects tree health mostly by promoting leaf abscission (Graniti 1993; Yagzo et al., 2026c). The extent of leaf loss (an indicator for plant health, in %), which was used in this study as an indicator for disease intensity, was visually estimated by two experienced individuals (the same two in all assessments) at four canopy orientations of the experimental trees. Score of 0% implies that all leaves remained intact, and the trees seemed healthy with full, dense canopy; score of 50% implies that about half of the leaves had abscised and the trees’ canopy seemed transparent and score of 100% implies that all the leaves had abscised and the trees seemed as being completely defoliated (Gilat et al. 2027a). The extent of leaf loss was assessed in early May at the peak of the second disease episode (Ygzao et al., 2026c). As indicated above, the peak of the second disease episode coincides with the transition from the end of flowering to the onset of fruit set (BBCH stage 70; Sanz-Cortés et al., 2002). It should be noted that leaf abscission may result not only from peacock eye disease but also from other biotic factors, including fungal pathogens and insect pests, as well as abiotic stresses such as drought, waterlogging, salinity, nutrient imbalances, damage during fruit harvesting and temperature extremes. These factors can impair physiological functioning or damage leaf tissues, thereby inducing premature senescence and leaf abscission (Martin and Sibbett, 2005). Furthermore, because the assessors evaluated the entire tree rather than individual branches, it was not always possible to distinguish between leaf loss occurring during the current season and that resulting from the previous season. Accordingly, within each experiment, differences in the extent of leaf loss between fungicide-treated and untreated trees were attributed primarily to the effects of peacock eye disease.

The development of peacock eye disease, the extent of leaf loss, and the effects of fungicide applications in these experiments have been described in our previous publications (Gilat et al., 2027a; Ygzao et al., 2026b) and are therefore not discussed in detail here. Briefly, infection events, as defined by PedMan, occurred during the autumn in six of the seven experiments, resulting in substantial increases in disease severity and the extent of leaf loss during the subsequent growing seasons. In these experiments, fungicide applications significantly reduced the extent of leaf loss by 46.4–72.6% relative to the untreated control. In contrast, in the experiment conducted in Haruvit during the 2024/5 growing season, environmental conditions were unfavorable for disease development. Consequently, the disease did not develop, and no statistically significant differences in the extent of leaf loss were observed between fungicide-treated and untreated plots (Gilat et al., 2027a).

#### Yield and yield components evaluation

Effects of the treatments on yield components and on final fruit yield and were evaluated in all seven experiments. Fruit harvest dates were determined by the growers, and the experimental trees were harvested shortly before or during the commercial harvesting period of each orchard. In Kfar Kish, harvesting was conducted on 19 September 2023, 1 December 2024, 19 October 2025 and 8 October 2026, for the corresponding 2022/3, 2023/4, 2024/5 and 2025/6 growing seasons, respectively. In Haruvit harvesting was performed in 17 November 2024, 27 October 2025 and 8 October 2026. The early harvests were for commercial table olive production and the later ones for oil production. Fruit yield (kg) was determined separately for each experimental plot (tree). To facilitate comparisons between experimental sites with different tree spacing, yield per hectare (ha) was estimated by multiplying the yield per tree by planting density (number of trees per ha). A random sample of approximately 2 kg of fruit was collected from harvested fruits from each tree. Mean individual fruit weight was determined by weighing a subsample of 100 fruits. Fruit number per tree was then estimated by dividing the total fruit yield per tree by mean individual fruit weight. Olive fruit oil content (%) in fruit paste was determined in Gilat experimental Station using a calibrated near-infrared (NIR) spectrometer (OliveScan™, Foss, Denmark), according to the method described by Zipori et al. (2016). Oil yield per hectare was calculated by multiplying fruit yield per hectare and fruit oil content. Data recorded or estimated for each experimental replicate were used to calculate the treatments mean and standard deviations (SD).

### The effects of leaf removal at different times on yield and its components

As mentioned above, the most significant effect of peacock eye disease on olive trees is leaf abscission. To investigate the effects of leaf loss on fruit yield and its components, leaf abscission was simulated by manually removing leaves at different times during the growing season, corresponding to different stages of fruit development. Four experiments were conducted in the Inner Coastal Plains during the 2022/3 to 2025/6 growing seasons in commercial orchards of cv. Souri. Experiments 1 and 3 were conducted in Kfar Ben Noon (31.864651° N, 34.952042° E), Experiment 2 in Gezer (31.878973° N, 34.916721° E), and Experiment 4 in Haruvit (31.747603° N, 34.856946° E).

The experimental units in all four experiments were perennial branches. Branches approximately 1.5 cm in diameter and bearing 300–500 leaves were selected and marked on the southeastern side of the trees, which tends to exhibit low disease severity due to restricted wetness periods (Ygzao et al., 2026a). Each experiment included two or three treatments. In treatment 1 (untreated control), leaves on the selected branches were left intact throughout the growing season. In treatments 2 and 3, all leaves on the marked branches were carefully removed, ensuring that the inflorescences, fruitlets, and developing fruits remained undamaged. Leaf removal was performed on the following calendar dates and fruit development stages: Experiments 1 and 2 - May 14 (stage 70) or July 10 (stage 75), 2023; Experiment 3 - May 28, 2024 (stage 74); and Experiment 4 - April 23 (stage 65) or July 27 (stage 76), 2026. The experiments were arranged in a randomized complete block design (RCBD). Each block consisted of a single tree, with all treatments applied to separate perennial branches within each tree. The treatments were replicated four or five times. Data collected from individual replicates were used to calculate treatment means and standard deviations (SD).

The effects of the treatments on the reproductive parameters and their accumulation were evaluated periodically throughout the growing season. At each assessment date, the numbers of inflorescences and fruitlets/fruits were recorded on the marked perennial branches. Subsequently, 2 – 5 fruitlets/fruits were collected from each branch, transported to the laboratory, and weighed. At the final assessment, conducted shortly before commercial harvest, all remaining fruits on the marked branches were harvested, transported to the laboratory, counted and weighed. The collected data were used to assess the effects of leaf removal timing on the temporal changes in the number of fertile inflorescences (i.e., inflorescences bearing fruitlets or fruits) per branch, the number of fruitlets/fruits per branch, individual fruitlet/fruit weight (g), and fruit yield per branch (g). In this report, the effects of leaf removal timing on the temporal dynamics of yield and yield component development are first presented for one representative experiment (Experiment 4), as the patterns observed in the other experiments were generally similar. Subsequently, the effects of leaf removal timing on final yield and its components, expressed relative to the untreated control, are presented for all experiments.

### The quantitative relationship between peacock eye intensity and fruit yield

Data collected from the fungicide-spraying experiments were used to formulate the damage function, defined as the quantitative relationship between disease intensity and yield. The single-point model was used to establish this relationship. In this model, the extent of leaf loss at the peak of the second disease episode was used as an indicator of disease intensity. The extent of leaf loss was selected because it represents the most significant effect of peacock eye disease on olive trees. The peak of the second disease episode was selected as the critical assessment time because it occurred toward the end of flowering and, as discussed below, coincided with the period when disease-induced yield reduction was most pronounced, primarily through a reduction in the number of developing fruitlets.

Our initial analyses aimed to quantify the relationship between the extent of leaf loss and yield using data collected from individual experimental plots across the seven experiments described in this study. In the first set of analyses, simple linear and nonlinear regression models were fitted, with current-season yield (t/ha) as the dependent variable and the extent of leaf loss at the end of flowering (%) as the independent variable. However, all regression models were statistically nonsignificant, most likely due to the substantial variation in yield associated with the alternate-bearing nature of olive trees. To account for this source of variation, previous-season yield in each experimental plot was subsequently included as a second independent variable. This approach required excluding data from the experiments conducted in Kfar Kish during the 2022/3 growing season and in Haruvit during the 2023/4 growing season, as yield data from the preceding seasons were unavailable for these sites. In this second set of analyses, multiple linear and nonlinear regression models were fitted. Models’ performance was evaluated based on the *F*-statistic, coefficient of determination (*R²*), overall model significance (*P*-value), significance of individual model parameters, Akaike Information Criterion (AIC), Bayesian Information Criterion (BIC), and root mean square error (RMSE).

After establishing the damage function, it was used to estimate yield reductions associated with different levels of leaf loss. Specifically, we calculated the difference between actual yield (*i.e*., the yield obtained from diseased plots) and healthy-plot yield (*i.e*., the yield obtained from disease-free plots). Yield terminology follows Savary and Willocquet (2020).

### Data analyses

Appropriate statistical methods were used for data analysis. Treatment means were compared using Student’s *t*-tests or analysis of variance (ANOVA) followed by Tukey’s HSD test (*P* < 0.05), as appropriate. Relationships between variables were examined using simple or multiple linear and nonlinear least-squares regression models, depending on the nature of the data and the specific research question. Model selection was guided by the coefficient of determination (*R*²), adjusted *R*², overall model significance (*P*-value), parameter significance, root mean square error (RMSE), Akaike Information Criterion (AIC), and Bayesian Information Criterion (BIC). Statistical analyses were performed using JMP Pro 16 (SAS Institute Inc.) and Python.

## Results

### The effects of fungicide application against peacock eye disease on yield and its components

The effects of fungicide applications against peacock eye disease on yield and its components were evaluated in seven experiments conducted at two locations over three or four consecutive growing seasons. Four main treatments were included in the experimental design, although not all treatments were implemented in every experiment (Tables 1 and 2). Accordingly, the comparisons presented below were restricted to experiments that included the relevant treatments.

**Table 1.** Effects of spraying against *V. oleaginea* on olive yield as determined in the experiments conducted in Kfar Kish (A) and (B) Haruvit.

| **A** |  |  |  |  |  |  |  |  |  |
| Spraying in: |  | 2022/3 |  | 2023/4 |  | 2024/5 |  | 2025/6 |  |
| Previous season | Current season | Fruit weight (g) | Fruit number (/ tree) | Fruit weight (g) | Fruit number (/ tree) | Fruit weight (g) | Fruit number (/ tree) | Fruit weight (g) | Fruit number (/ tree) |
|---|---|---|---|---|---|---|---|---|---|
| Control | Control | 3.17 a | 6,537 b | 4.22 a | 3,069 b | 2.93 a | 6,419 a | nd | nd |
| Control | Sprayed | 2.88 a | 11,696 a | 4.00 a | 7,598 a | 3.20 ab | 3317 a | 2.81 a | 16,649 a |
| Sprayed | Control | nd | nd | 3.79 a | 3,676 b | 3.53 ab | 5297 a | nd | nd |
| Sprayed | Sprayed | nd | nd | 3.52 a | 11,499 a | 3.58 b | 5,280 a | 2.52 a | 22,804 a |
| **B** |  |  |  |  |  |  |  |  |  |
| Spraying in: |  | 2023/4 |  | 2024/5 |  | 2025/6 |  |  |  |
| Previous season | Current season | Fruit weight (g) | Fruit number (/ tree) | Fruit weight (g) | Fruit number (/ tree) | Fruit weight (g) | Fruit number (/ tree) |  |  |
| Control | Control | 3.96 a | 7,747 b | 3.18 a | 13,871 a | 3.79 a | 1,649 a |  |  |
| Control | Sprayed | 3.70 a | 12,577 a | nd | nd | nd | nd |  |  |
| Sprayed | Control | nd | nd | nd | nd | 4.14 a | 803 a |  |  |
| Sprayed | Sprayed | nd | nd | 3.10 a | 16,937 a | nd | nd |  |  |

<sup>x</sup>In this experiment environmental conditions were not conducive to disease development and differences in the extent of leaf loss between fungicide-treated and untreated plots were not statistically significant (Gilat et al., 2026a).
<sup>y</sup>In each column, numbers followed by different letters differ significantly as determined by the HSD test at *P* ≤ 0.05
<sup>z</sup>nd = not detected

**Table 2.** Effects of spraying against *V. oleaginea* on yield components, fruit weight and fruit number, as determined in the experiments conducted in Kfar Kish (A) and (B) Haruvit.

| **A** |  |  |  |  |  |  |  |  |  |
| Spraying in: |  | 2022/3 |  | 2023/4 |  | 2024/5 |  | 2025/6 |  |
| Previous season | Current season | Fruit weight (g) | Fruit number (/ tree) | Fruit weight (g) | Fruit number (/ tree) | Fruit weight (g) | Fruit number (/ tree) | Fruit weight (g) | Fruit number (/ tree) |
|---|---|---|---|---|---|---|---|---|---|
| Control | Control | 3.17 a | 6,537 b | 4.22 a | 3,069 b | 2.93 a | 6,419 a | nd | nd |
| Control | Sprayed | 2.88 a | 11,696 a | 4.00 a | 7,598 a | 3.20 ab | 3317 a | 2.81 a | 16,649 a |
| Sprayed | Control | nd | nd | 3.79 a | 3,676 b | 3.53 ab | 5297 a | nd | nd |
| Sprayed | Sprayed | nd | nd | 3.52 a | 11,499 a | 3.58 b | 5,280 a | 2.52 a | 22,804 a |
| **B** |  |  |  |  |  |  |  |  |  |
| Spraying in: |  | 2023/4 |  | 2024/5 |  | 2025/6 |  |  |  |
| Previous season | Current season | Fruit weight (g) | Fruit number (/ tree) | Fruit weight (g) | Fruit number (/ tree) | Fruit weight (g) | Fruit number (/ tree) |  |  |
| Control | Control | 3.96 a | 7,747 b | 3.18 a | 13,871 a | 3.79 a | 1,649 a |  |  |
| Control | Sprayed | 3.70 a | 12,577 a | nd | nd | nd | nd |  |  |
| Sprayed | Control | nd | nd | nd | nd | 4.14 a | 803 a |  |  |
| Sprayed | Sprayed | nd | nd | 3.10 a | 16,937 a | nd | nd |  |  |

<sup>x</sup>In this experiment environmental conditions were not conducive to disease development and differences in the extent of leaf loss between fungicide-treated and untreated plots were not statistically significant (Gilat et al., 2026a).
<sup>y</sup>In each column, numbers followed by different letters differ significantly as determined by the HSD test at *P* ≤ 0.05
<sup>z</sup>nd = not detected

In six of the seven experiments, the PedMan system issued infection alerts, indicating that environmental conditions were conducive to disease development. In four of these experiments, fungicide sprays against peacock eye disease were applied for the first time during the current growing season (the control-sprayed treatment). In three of these four experiments, mean yield in this treatment (7.03 ± 2.07 t/ha; mean ± SD) was significantly higher than that in the corresponding control-control treatment (4.52 ± 1.32 t/ha). In the fourth experiment, conducted at Kfar Kish in 2024/5, the difference between these treatments was not significant. Notably, yields were low across all treatments in this experiment, possibly reflecting the alternate-bearing nature of the crop. In three experiments, fungicide sprays had been applied during the previous growing season but not during the current one (the sprayed-control treatment). Mean yield in this treatment (2.30 ± 1.43 t/ha) did not differ significantly from that in the corresponding control-control treatment (2.42 ± 1.15 t/ha). In three experiments, fungicide sprays were applied during both the current and the previous growing seasons (the sprayed-sprayed treatment). Although the mean yield in this treatment (8.57 ± 3.73 t/ha) was higher than yield in the corresponding control-sprayed treatment (7.01 ± 2.88 t/ha), the differences were insignificantly. The results presented in Table 1 suggest that the effect of spraying on fruit yield is also influenced by the yield in the previous growing season, presumably reflecting the effect of alternate bearing. Therefore, the effects of both, previous-season yield and spraying on current-season yield, were further examined (Figure 1). This analysis revealed that the contribution of spraying to current-season yield was greater following a low-yielding (OFF) season than following high-yielding (ON) season.

**Figure 1.**
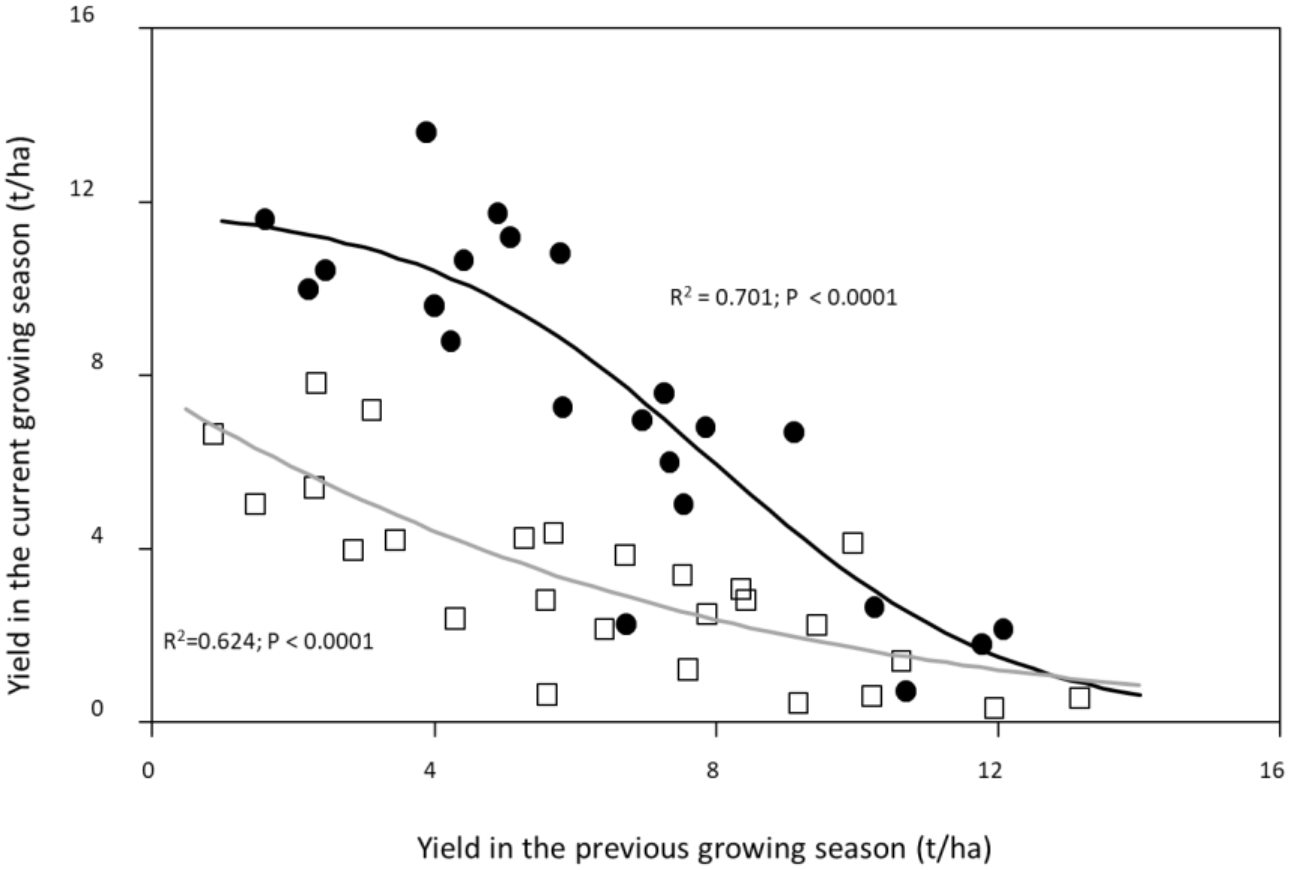
Relationship between current- and previous-season yields in olive trees sprayed with fungicides to control *Venturia oleaginea* during the current growing season (solid black circles; black regression line) and in unsprayed trees (open squares; gray regression line). Experiments were conducted at Kfar Kish and Haruvit during the 2023/4 to 2025/6 growing seasons. The coefficients of determination (*R²*) and the overall model significance (*P*) of the sigmoid regression equations fitted to the data are indicated in the panel.

In one experiment, conducted at Haruvit in 2024/25, the PedMan system did not issue any infection alerts, indicating that environmental conditions were not conducive to disease development. In this experiment, no significant difference in yield was detected between the control-control and sprayed-sprayed treatments (Table 1B).

Fruit oil content in olive paste (%) was determined by near-infrared spectroscopy (NIR) in six of the experiments. Oil content varied among experiments, with the highest average value recorded in the Kfar Kish 2023/4 experiment (27.8%) and the lowest in the Kfar Kish 2025/6 experiment (16.6%). These differences were attributed mainly to differences in irrigation level and harvesting dates, which affected fruit maturity at harvest. Nevertheless, within each experiment, fungicide spraying had only minor and statistically insignificant effects on oil content. For example, in the Kfar Kish 2023/4 experiment, oil content in the four treatments (control-control, control-sprayed, sprayed-control, and sprayed-sprayed) was 27.6, 28.4, 27.9, and 27.5%, respectively. Consequently, the effect of fungicide spraying on oil yield (t/ha) was similar to its effect on fruit yield (Table 1).

The effects of the treatments on yield components were evaluated in all seven experiments. In three experiments (Kfar Kish 2022/23 and 2023/24, and Haruvit 2023/24), differences in fruit yield (t/ha) between the sprayed and control treatments were statistically significant. In all three experiments, these differences were accompanied by significant differences in the number of fruits per tree. In contrast, differences in individual fruit weight between the treatments were not statistically significant in any of these experiments. In the remaining four experiments, differences in fruit yield between the sprayed and control treatments were not statistically significant. Similarly, no significant differences in the number of fruits per tree were detected in any of these experiments. Differences in individual fruit weight between the treatments were statistically insignificant in three of the four experiments, with Kfar Kish 2024/25 being the only exception (Table 2).

Because previous-season yield interacted with the effect of fungicide spraying on current-season fruit yield (Figure 1), we further examined whether a similar interaction occurred for the two main yield components: fruit number per tree and individual fruit weight. The effects of previous-season yield on fruit number per tree followed a pattern similar to that observed for fruit yield. Specifically, the increase in fruit number associated with fungicide spraying was greater following a low-yielding (OFF) season than following a high-yielding (ON) season (Figure 2A). Previous-season yield also affected individual fruit weight, which was lower following a low-yielding season than following a high-yielding season. However, fungicide spraying had only a minor effect on individual fruit weight (Figure 2B).

**Figure 2.**
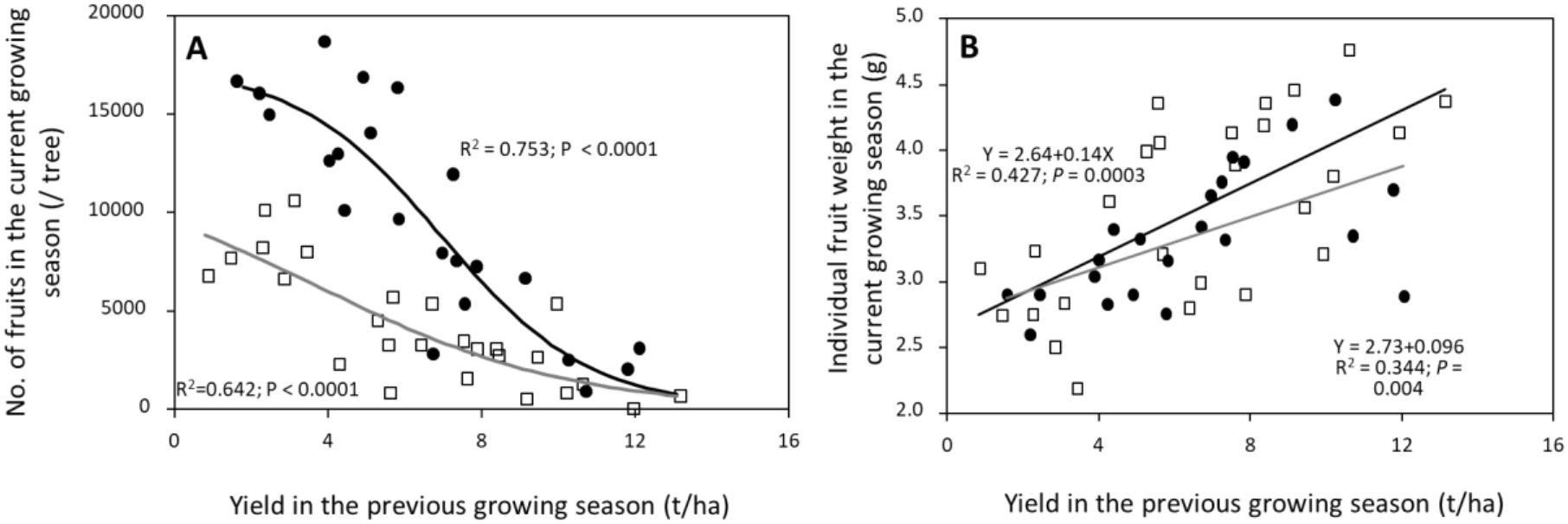
Relationship between the number of fruits per tree (A) or individual fruit weight (B) in the current season and previous-season yield in olive trees sprayed with fungicides to control *Venturia oleaginea* during the current growing season (solid black circles; black regression line) and in unsprayed trees (open squares; gray regression line). Experiments were conducted at Kfar Kish and Haruvit during the 2023/4 to 2025/6 growing seasons. The coefficients of determination (*R²*) and the overall model significance (*P*) of the sigmoid regression equations fitted to the data in panel A are indicated.

Finally, we examined whether fungicide spraying affected the relationships between the two yield components and fruit yield. Fruit yield was strongly correlated with the number of fruits per tree (*P* < 0.0001; *R²* > 0.90), with higher yields associated with a greater number of fruits per tree. Fungicide spraying did not affect this relationship (Figure 3A). The relationship between individual fruit weight and fruit yield was also statistically significant (*P* < 0.01), but considerably weaker (*R²* = 0.25–0.36). Higher yields were associated with lower individual fruit weight. This relationship appeared to differ between the sprayed and control treatments, with the effect of spraying being more pronounced for lighter fruits than for heavier ones (Figure 3B).

**Figure 3.**
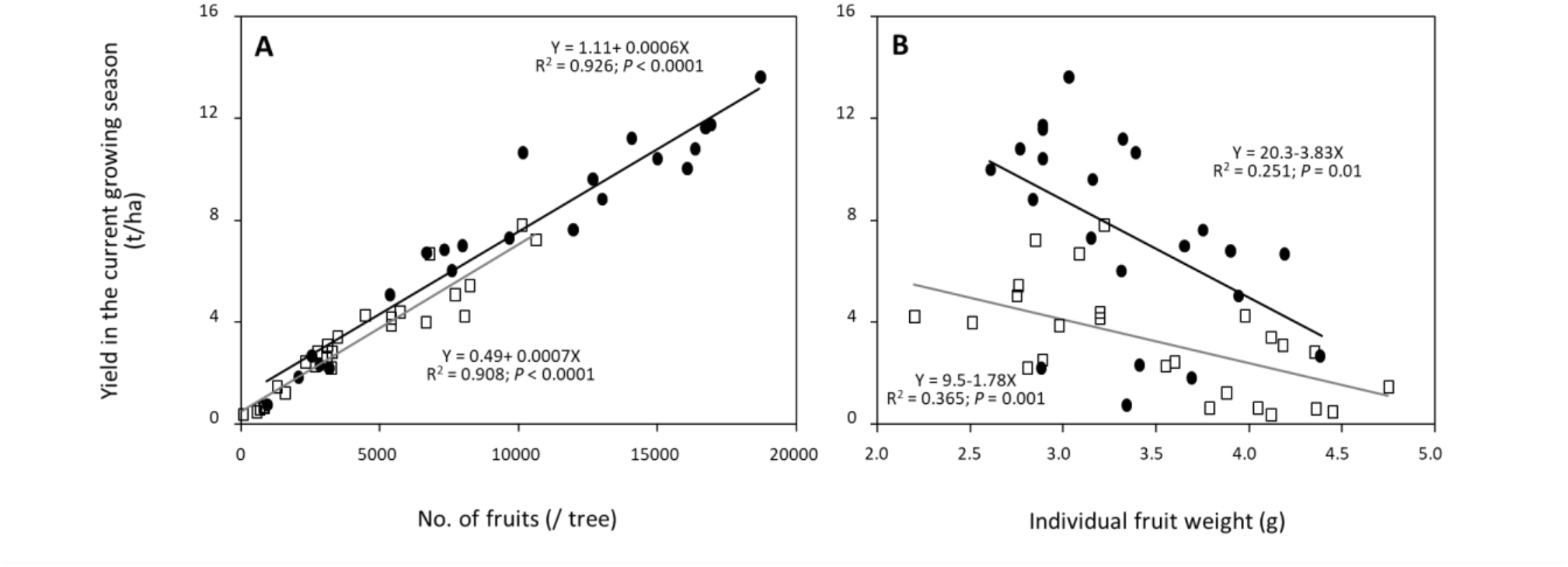
Relationship between the number of fruits per tree (A) or individual fruit weight (B) and current season yield in olive trees sprayed with fungicides to control *Venturia oleaginea* during the current growing season (solid black circles; black regression lines) and in unsprayed trees (open squares; gray regression lines). Experiments were conducted at Kfar Kish and Haruvit during the 2023/4 to 2025/6 growing seasons.

### The effects of leaf removal at different times on yield and its components

To examine how leaf abscission timing affect productivity, we examined the effects of leaf removal on the seasonal dynamics of fruit yield and its components. Here we present the results of experiment 4 in which the leaves were removed either on April 23, corresponding approximately to mid-flowering (stage 65), or on July 27, corresponding approximately to the end of endocarp hardening (stage 76). Leaf removal at mid-flowering resulted in an immediate decrease in the number of fertile inflorescences and fruitlets per branch (reductions of 66.4–70.3% relative to the untreated control) (Figures 4A, B). This reduction remained until fruit maturity. The rate of individual fruitlet/fruit weight accumulation was not affected until approximately 45 days after leaf removal (stage 74), after which the rate decreased slightly and remained lower until fruit maturity. By the end of the experiment, individual fruit weight was significantly lower (by 24.7%) than that of fruits developing on untreated branches. Fruit yield accumulation per branch reflected the combined effects on these two yield components. Following leaf removal at mid-flowering, fruit yield accumulation was markedly reduced throughout the growing season and by the end of the experiment fruit yield per branch was 77.5% lower than in the untreated control (Figure 4D).

**Figure 4.**
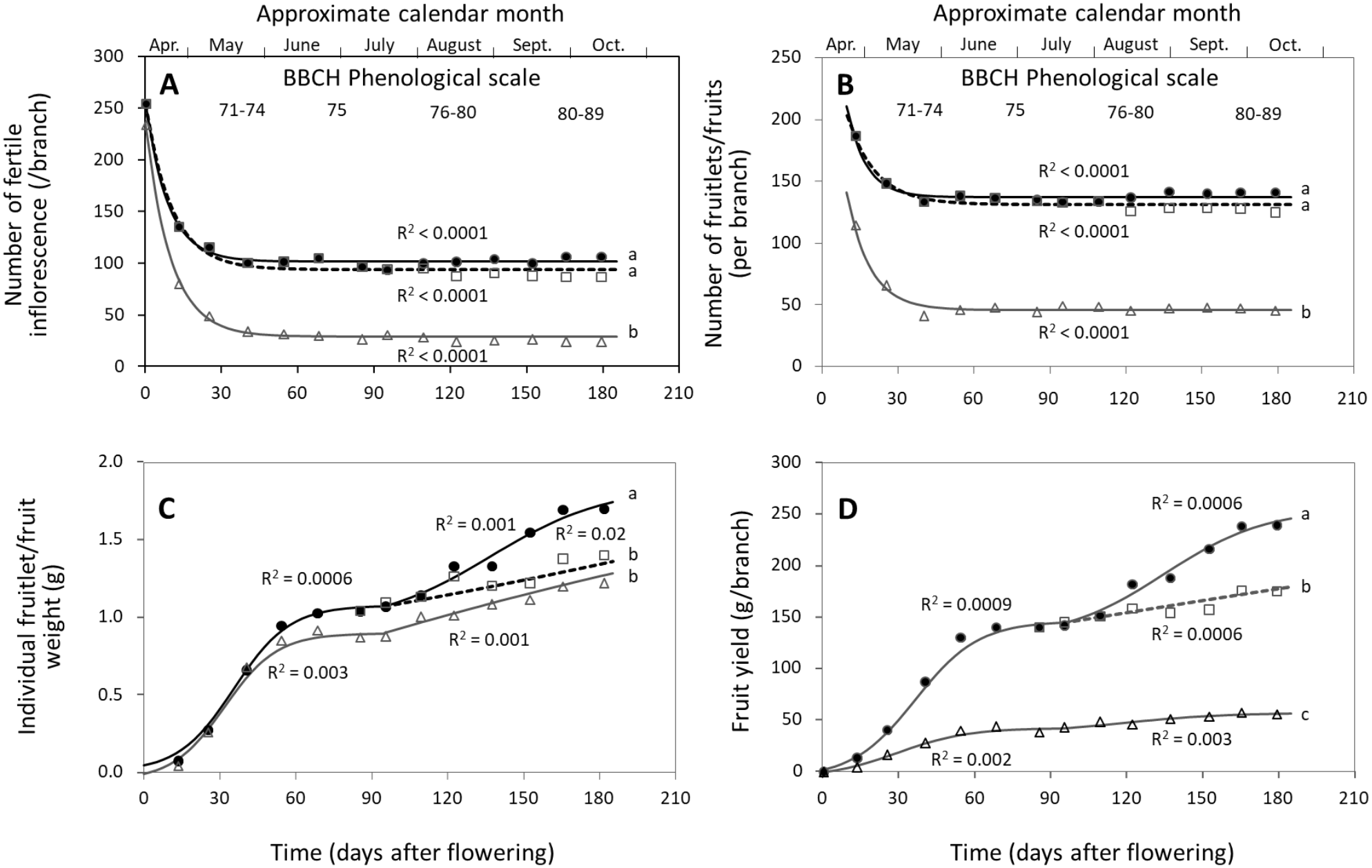
Effects of leaf removal on the number of fertile inflorescences (A) and fruitlets/fruits (B) per branch, individual fruit weight (C), and yield (D). Leaves were either retained attached (filled circles, solid black regression line) or removed in mid-April (open triangles; solid gray regression lines) or late-July (open squares; dashed black regression lines). The coefficients of determination (*R²*) and the overall model significance (*P*) of the regression equations fitted to the data are indicated in each panel. Different lowercase letters next to the final assessment records indicate significant differences among treatments (*P* < 0.05). The approximate calendar month corresponding to each fruit development stages according to BBCH scale (Sanz-Cortés et al., 2002) are indicated in the upper X axes.

Leaf removal in late July, at the end of endocarp hardening (stage 76), had no effect on the number of fertile inflorescences or on the number of fruits per branch. However, the rate of individual fruit weight accumulation decreased following leaf removal, resulting in a significantly lower individual fruit weight by the end of the experiment (22.5% lower than that of fruits developing on untreated branches). The reduction in fruit yield accumulation per branch corresponded to the reduction in individual fruit weight, reaching 27.1% by the end of the experiment (Figure 4C).

Next, we present the effects of leaf removal on fruit yield and yield components at fruit maturity in all four experiments. Leaf removal in April, corresponding approximately to mid-flowering (stage 65), reduced fruit yield and fruit number per branch by approximately 80% relative to the untreated control. The magnitude of this effect decreased as leaf removal was delayed. When leaves were removed in late-July, corresponding approximately to the end of endocarp hardening (stage 76), fruit yield and fruit number per branch were reduced by only 15–20%. The effects of leaf removal timing on individual fruit weight followed a different pattern. Leaf removal in April reduced individual fruit weight by 29% relative to the untreated control. This effect decreased markedly as leaf removal was delayed until mid-June, corresponding approximately to the end of the first fruit expansion phase (stage 74). However, when leaf removal was further delayed until late-July (stage 76), its effect on individual fruit weight increased again, reaching approximately 15% (Figure 5).

**Figure 5.**
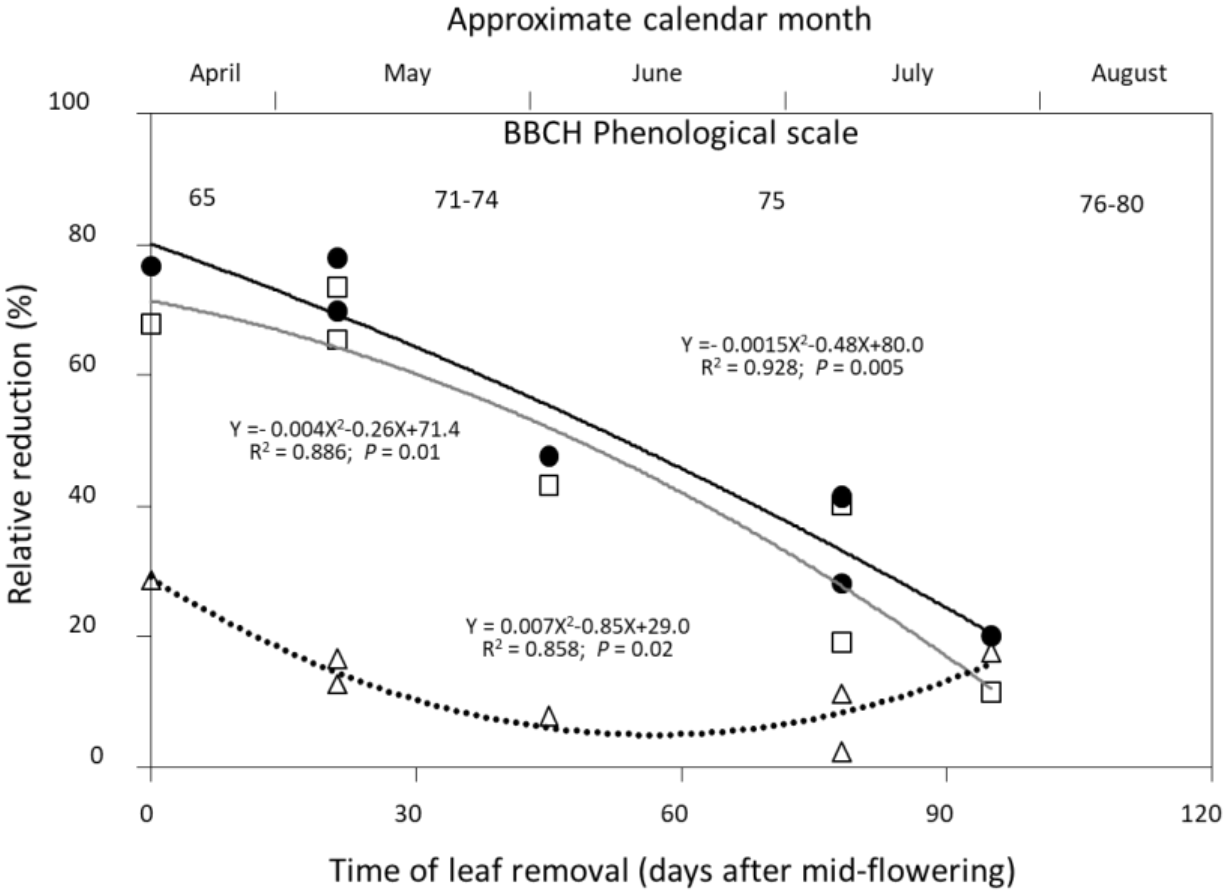
Effects of the time of leaf removal after mid-flowering on the relative reduction in fruit yield per branch (filled circles, solid black line), fruit number per branch (open squares, solid gray line), and individual fruit weight (open triangles, dashed black line). The approximate calendar month corresponding to each fruit development stages according to BBCH scale (Sanz-Cortés et al., 2002) are indicated in the upper X axis.

### The quantitative relationship between peacock eye intensity and fruit yield

Data recorded in the fungicide-spraying field experiments were used to quantify the relationship between the extent of leaf loss and fruit yield (the damage function). The damage function was constructed using the single-point model and the extent of leaf loss at the end of flowering (stage 70) was defined as the critical point. Attempted to define the damage function using the extent of leaf loss as the sole parameter failed and resulted in insignificant model (Figure 6). Including yield in the previous season using a double-nonlinear formulation, combining a sigmoidal alternate-bearing response with exponential disease decay, resulted in the following damage function:

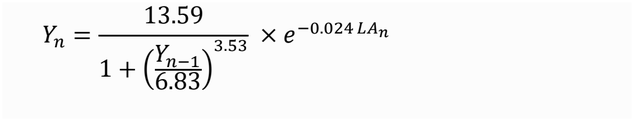

**Figure 6.**
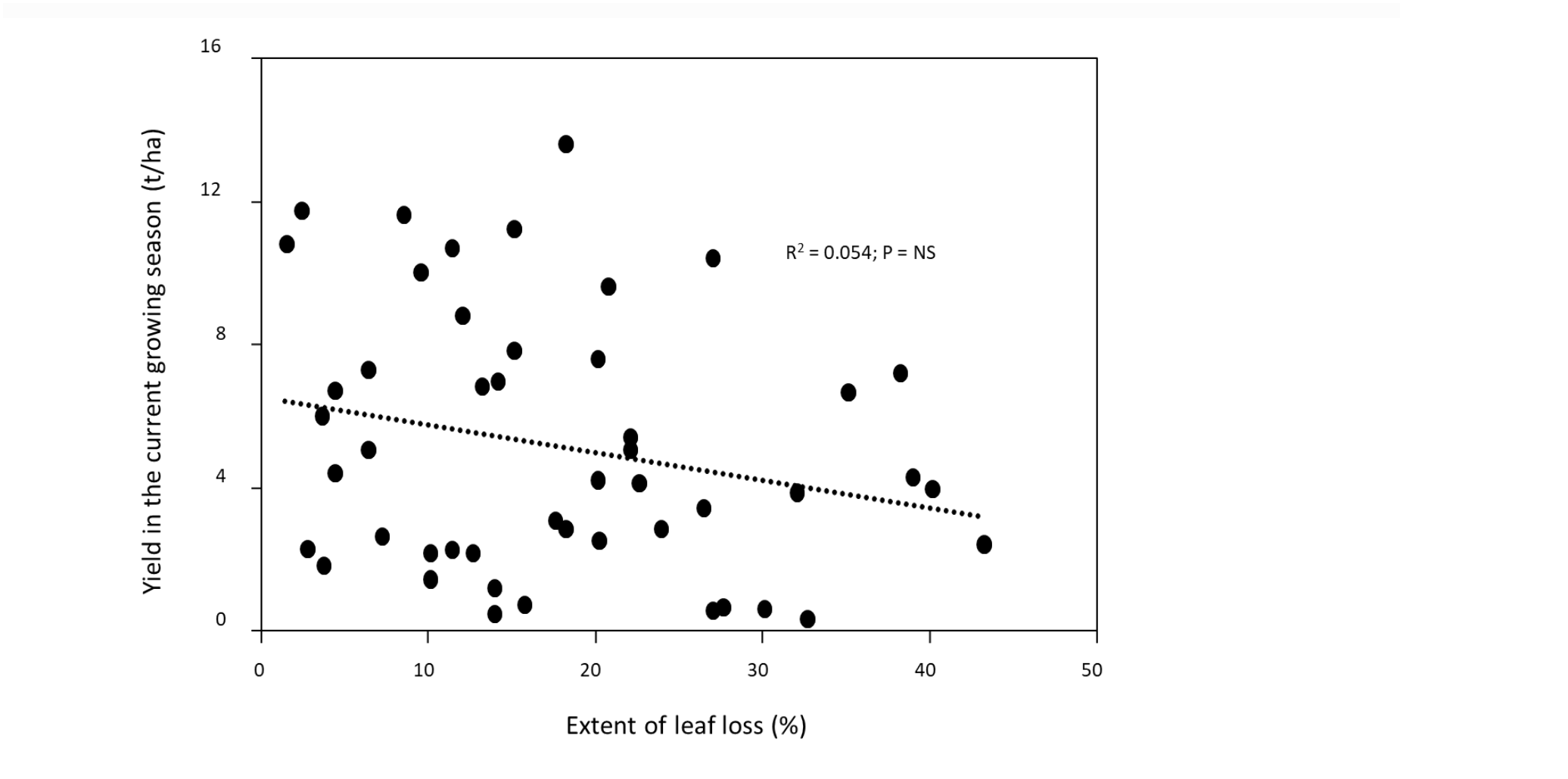
Relationship between the extent of leaf loss and current-season olive yield (the damage function). The relationship between leaf loss at the end of flowering and current-season yield was not statistically significant. Therefore, the regression line is shown for illustrative purposes only. The model was based on data collected in experiments conducted at Kfar Kish and Haruvit during the 2023/4–2025/6 growing seasons.

Where *Y_ₙ_* and *Y_ₙ₋₁_* represent yield (t/ha) in the current and previous growing seasons, respectively, and *LAₙ* represents the extent of leaf loss (%) at the end of flowering. The attainable yield is 13.59 t/ha. All model parameters were highly significant: the upper-asymptote yield (the attainable yield sensu Savary and Willocquet; 2020) is 13.59 ± 2.22 t/ha (*P* = 2.3×10⁻⁷); the sigmoidal inflection point and steepness coefficient for previous-season yield (alternate-bearing effect) are 6.83 ± 0.69 t/ha (*P* = 7.4×10⁻¹³) and 3.53 ± 1.04 (*P* = 0.001), respectively; and the relative decay rate due to leaf abscission is 0.024 ± 0.006 per 1% leaf loss (*P* = 6.3×10⁻⁴). The statistics of the damage function model are *R²* = 0.585; *P* = 1.6×10⁻⁸; F = 20.71; RMSE = 2.31; AIC = 224.8 and BIC = 232.3.

A three-dimensional surface plot of the damage function is presented in Figure 7. The plot illustrates the combined effects of previous-season yield (representing the alternate-bearing effect) and the extent of leaf loss (representing the disease effect) on current-season yield. Both higher previous-season yields and greater leaf loss were associated with lower current-season yields.

**Figure 7.**
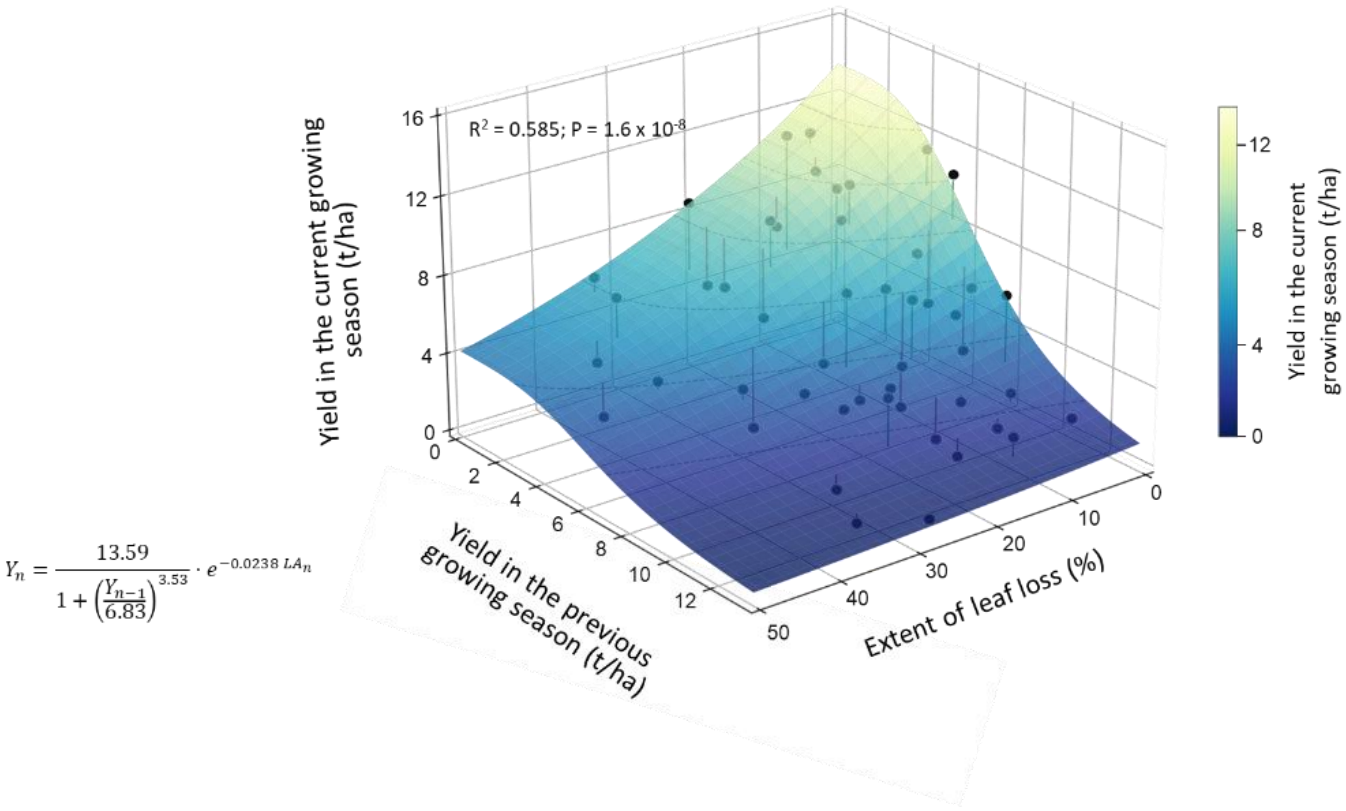
Three-dimensional surface plot illustrating the effects of the extent of leaf loss associated with *Venturia oleaginea* infection on olive yield (the damage function). Current-season yield (Z-axis) is expressed as a function of leaf loss at the end of flowering (disease effect; X-axis) and previous-season yield (the alternate bearing effect; Y-axis). Solid black circles represent observed field plots, and vertical stems indicate positive and negative residuals relative to the fitted surface. The coefficients of determination (*R²*) and the overall model significance (*P*) of the regression equation fitted to the data are indicated in the panel. The model was based on data collected in experiments conducted at Kfar Kish and Haruvit during the 2023/4–2025/6 growing seasons.

The reductions in olive fruit yield associated with each of these two factors are presented in Figure 8. The effect of alternate bearing on current-season yield was more pronounced than that of disease-induced leaf loss. Specifically, during a low-yielding (OFF) season, which follows a high-yielding (ON) season, the yield reduction attributable to disease-induced leaf loss was relatively small. In contrast, during a high-yielding (ON) season, which follows a low-yielding (OFF) season, the corresponding yield reduction was substantially greater. For example, during an OFF season, assuming that the yield in the previous growing season was 10 t/ha, a leaf loss of 40% was associated with an expected reduction in current-season yield of 1.66 t/ha. In contrast, during an ON season, assuming that the yield in the previous growing season was 4 t/ha, the expected yield reduction under the same extent of leaf loss (40%) was 6.98 t/ha, representing a difference of 5.32 t/ha between the two scenarios.

**Figure 8.**
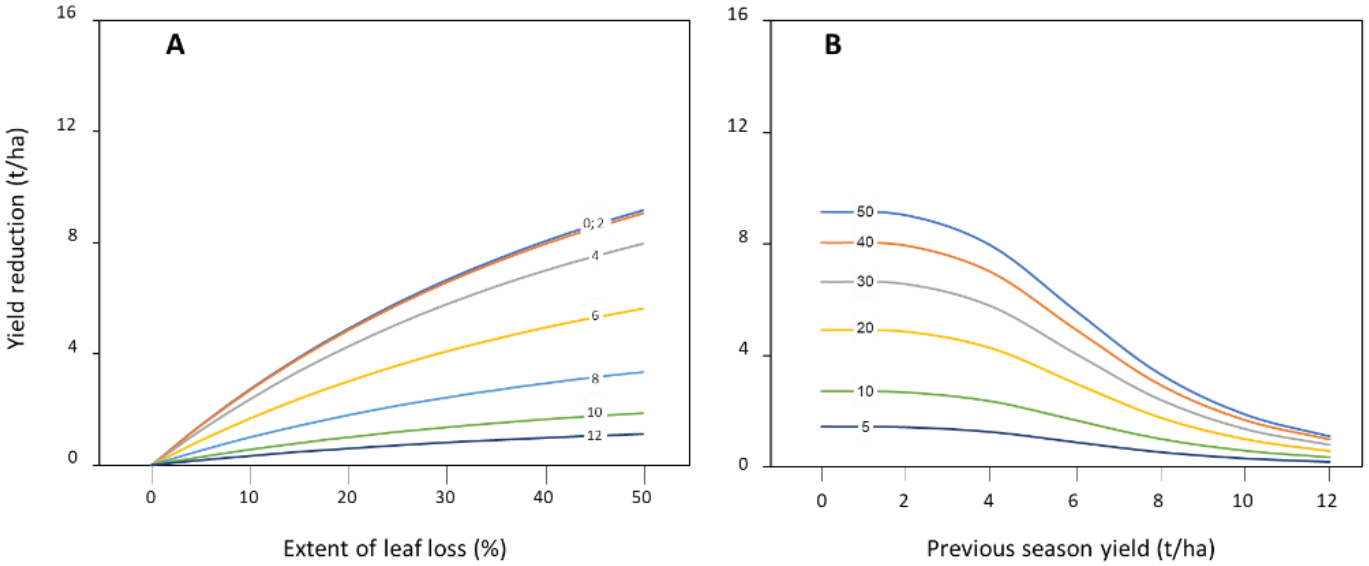
Damage functions for *Venturia oleaginea* in olive. (A) Differences in fruit yield between diseased and healthy plots accounting for alternate bearing. Previous-season yield values (t/ha) are indicated on the corresponding curves. (B) Differences in fruit yield between diseased and healthy plots accounting for the extent of leaf loss. The extent of leaf loss (%) is indicated on the corresponding curves. Data were calculated using the damage function described in the text. Yield definitions follow Savary and Willocquet (2020).

## Discussion

In this study, we investigated the effects of peacock spot disease severity and its chemical control on olive productivity. Despite the widespread occurrence and recognized economic importance of olive peacock spot (Graniti, 1993; Issa et al., 2019; Agosteo and Schena, 2023; Buonaurio et al., 2023), relatively few studies have quantitatively assessed the impact of the disease, and its control, on fruit and oil yields (MacDonald et al., 2000; Issa et al., 2019; Almadi et al., 2024). These knowledge gaps may be attributed to several factors. First, the effects of the disease on productivity are predominantly indirect and cumulative, resulting mainly from premature defoliation, reduced vegetative growth, impaired inflorescence development, and decreased fruit set, rather than from direct damage to the fruit. Second, isolating the effects of disease severity on tree productivity is challenging because olive yield is strongly influenced by alternate bearing, climatic conditions, cultivar susceptibility to the disease, and orchard management practices. Furthermore, substantial natural variation in yield, even among neighboring trees within the same orchard, makes it difficult to distinguish the specific contribution of disease severity and its control from other sources of variability. Consequently, previous research has largely focused on pathogen biology, disease epidemiology, cultivar susceptibility, and disease management, with comparatively little attention given to the quantitative assessment of yield losses. Thus, the relationship between disease-induced defoliation and actual fruit and oil yields, particularly under commercial orchard conditions, remains insufficiently understood. The present study addresses this knowledge gap by providing a quantitative assessment of the effects of peacock spot severity and chemical disease control on olive productivity.

During growing seasons characterized by environmental conditions favorable for disease development, properly timed fungicide applications significantly reduced premature defoliation and disease-associated leaf loss (Ygzao et al., 2026b; Gilat et al., 2027a; 2027b). Under these conditions, fungicide applications also had a positive effect on fruit yield. However, the magnitude of the yield response to spraying was strongly influenced by the alternate-bearing behavior of olive trees (Table 1). During ON seasons, following OFF seasons, fungicide applications resulted in substantial yield increases, whereas their contribution to yield improvement was considerably smaller, or even negligible, during OFF seasons (Figure 1). For example, assuming the yield in the previous season was 4 t/ha (an OFF season), fungicide applications increased the current-season yield by 6.15 t/ha, representing a 144% increase. In contrast, following a high-yielding ON season (e.g., 12 t/ha), the yield increase attributable to fungicide applications was only 0.43 t/ha (38.0%). Thus, although fungicide applications can prevent disease-induced leaf losses, this benefit does not necessarily translate into a consistent increase in fruit yield, particularly during OFF seasons. Given the economic and environmental costs associated with spraying, this raises the question of whether fungicide applications are justified during OFF seasons. From a multi-season perspective, it may be possible that restricting fungicide applications to ON seasons could result in greater economic benefits. Evaluating this possibility requires assessing the cumulative effects of different spraying strategies over multiple growing seasons, considering both disease control and fruit yield.

In a previous study (Gilat et al., 2027a), we evaluated the contribution of repeated fungicide applications over consecutive growing seasons to disease control. The results demonstrated a progressive increase in the effectiveness of multi-season spraying in reducing leaf loss, from an average reduction of 60.8% when sprays were applied only during one growing season, to 72.6% when sprays were applied during two growing seasons, and to 85.5% when applications were continued over three consecutive growing seasons. It was moted that assuming that fungicide applications are maintained in subsequent seasons and that their cumulative effect follows a similar logistic trend, disease-induced leaf loss is expected to become negligible after five consecutive years of proper spraying, potentially allowing infected trees to recover fully (Gilat et al., 2027a). In the current study, we examined how fungicide applications during one or two consecutive growing seasons affected fruit yield. Spraying for the first-time increased fruit yield by 55.5%, whereas spraying over two consecutive growing seasons resulted in a further 21.1% increase, although this additional increase was not statistically significant (Table 1). Similarly, our previous study showed that when sprays were applied during the preceding growing season but not during the current one (the sprayed-control treatment), leaf loss did not differ significantly from that observed in the control-control treatment (Gilat et al., 2027a). A comparable pattern was observed for fruit yield, with no significant difference between the sprayed-control and control-control treatments (Table 1).

The higher yields obtained in fungicide-treated plots were primarily attributable to an increase in the number of fruits per tree, rather than to an increase in individual fruit weight (Figures 2 and 3). Similar results were observed in previous studies (Mungianu et al., 2002; Issa et al., 2019; Almadi et al., 2024). Indeed, average fruit weight was lower in trees carrying heavier fruit loads (Table 2; Figures 2B and 3B). This inverse relationship between crop load and individual fruit weight is well documented in olive trees and is generally attributed to increased competition among developing fruits for available photoassimilates (Lavee and Wodner, 2004; Trentacoste et al., 2010; Gucci et al., 2014; Fernández et al., 2018; Dag et al., 2009). Collectively, these findings suggest that an increase in fruit number intensifies competition for assimilates, thereby limiting individual fruit growth. Thus, in the present study, the yield benefit associated with peacock eye disease control was expressed primarily through an increase in fruit number rather than fruit size. An important question, therefore, is at what stage of fruit development disease-induced defoliation led to increased fruit abscission, thereby reducing the number of fruits retained on the trees.

The results of the present study demonstrate that disease control did not affect oil content per fruit despite differences in disease-induced leaf loss between fungicide-treated and untreated control trees. Consequently, the effects of fungicide applications on oil yield per unit area closely mirrored their effects on fruit yield (Table 1). This observation is consistent with previous studies showing that crop load can affect fruit number and individual fruit weight without necessarily altering oil concentration in individual fruits (Trentacoste et al., 2010; Lavee and Wodner, 2004; López-Bernal et al., 2021). Oil accumulation in olive fruit accelerates markedly following pit hardening, when fruit water content begins to decline and oil accumulation increases rapidly (Trentacoste et al., 2010). Final oil concentration in olive fruit reflects the combined effects of cultivar-specific oil accumulation capacity and duration (harvesting timing), temperature and water availability during fruit development, and, under certain conditions, crop load (Trentacoste et al., 2010, 2012; Rondanini et al., 2014; Gucci et al., 2007). Thus, although disease-associated defoliation affected fruit yield, it did not appear to substantially alter oil accumulation within individual fruits. Nevertheless, this conclusion warrants further investigation under different environmental conditions and across a wider range of olive cultivars.

To investigate when peacock eye disease leads to increased fruit abscission, we simulated disease-induced defoliation by removing all leaves from perennial branches at different stages of fruit development and subsequently monitored the dynamics of fruit component formation. As expected, the effects of leaf removal on fruit number and individual fruit weight depended on the developmental stage at which defoliation was imposed (Figure 5). When leaves were removed at mid-flowering (stage 65), coinciding with the peak of the second disease episode, the resulting effects on yield components and final yield closely resembled those observed in disease-affected trees (Table 1; Figures 2 and 3). Monitoring the dynamics of yield component formation revealed that the effects of leaf removal were primarily expressed during the early stages of yield formation, between fruit set and pit hardening (stages 65 and 75, respectively; Figure 5). Thus, the period between flowering and pit hardening appears to represent a critical window during which disease-induced defoliation can substantially affect final yield, primarily by reducing fruit number. Similar patterns of disease-induced yield reduction have been reported in several other crops in which foliar diseases cause premature leaf abscission. Examples include Alternaria leaf spot, caused by *Alternaria macrospora*, in Pima cotton (Shtienberg, 1993); Asian soybean rust, caused by *Phakopsora pachyrhizi*, in soybean (Yang et al., 1991); and coffee leaf rust, caused by *Hemileia vastatrix*, in coffee (Brown et al., 1995). However, this response should not be generalized to all defoliating diseases, as the relative contributions of reproductive organ abortion and impaired organ filling to yield reduction depend on the specific pathosystem and the timing of disease development.

Limitation of photosynthesis during early reproductive development in olive restricts the supply of current assimilates—primarily soluble sugars and mannitol—to developing ovaries and fruitlets, intensifying sink competition and accelerating young fruitlet abscission. In orchard shading experiments, restricting photosynthetically active radiation during the fruit-set window lowers fruit growth rates and reduces final fruit number and oil yield, mirroring broader woody-crop evidence that carbohydrate starvation acts both energetically and as a stress signal. At the abscission zone (particularly the pedicel–rachis zone in immature olives), carbon shortage interacts with hormonal and redox signaling—lowering polar auxin (IAA) transport/retention while increasing sensitivity to ethylene and abscisic acid—to activate cell-wall-remodeling hydrolases and shed weaker sinks (Cherbiy-Hoffmann et al., 2015). As noted above, assessing crop losses caused by plant diseases requires establishing a quantitative relationship between disease intensity and crop yield (the damage function). Because the alternate-bearing behavior of olive trees interacts with the effects of disease on fruit yield, both factors should be incorporated into the damage function. To the best of our knowledge, the damage function developed in the present study (Figure 7) is the first to be formulated for the *V. oleaginea*–olive pathosystems across multiple consecutive growing seasons. Importantly, incorporating alternate bearing into the damage function provides a more biologically meaningful assessment of disease-associated yield losses by accounting for the dependence of disease impact on the inherent yield potential of each growing season. The damage function was highly statistically significant (*P* = 1.6 × 10⁻⁸), although the factors included in the model accounted for 58.5% of the variation in current-season yield (*R²* = 0.585). This level of explained variation should be considered in the context of the inherent complexity of empirical disease–yield relationships, which are influenced not only by disease intensity but also by environmental conditions and other non-disease-related factors. Nevertheless, the *R²* obtained in the present study is comparable, and even better than those reported in other studies (Gaunt, 1995; Laidig et al., 2022).

The damage function developed in this study enables the estimation of olive yield losses attributable to peacock eye disease under a range of conditions. Importantly, yield loss is not a fixed value but depends on both the yield potential in a given season and the extent of disease-induced leaf loss. Accordingly, compared with healthy plots, the absolute yield reduction may range from less than 0.1 t/ha under mild disease-induced leaf loss during OFF years to more than 9.2 t/ha under severe leaf loss during ON years. The corresponding relative yield reductions range from less than 5% to more than 70%, respectively (Figure 8).

Although estimates of absolute and relative yield losses are likely to vary across growing regions, environmental conditions, and olive cultivars, we suggest that the underlying principles governing yield loss, as described herein, and the general range of estimates may also be applicable to other olive-growing regions with a Mediterranean climate. By contrast, in regions characterized by different climatic conditions, the relationship between peacock eye disease severity and yield loss may differ. For example, in olive-growing regions with summer rainfall, precipitation during this period may promote the development of disease symptoms on developing fruits (Buonaurio et al., 2023). The occurrence of these additional symptoms may alter the damage function and, consequently, the relationship between disease severity and yield loss. Therefore, further studies are urgently needed to validate the damage function proposed in this study, both in Mediterranean-climate regions and across other climatic zones where olives are cultivated. The present study focused on the effects of peacock eye disease on olive yield and did not address its potential impact on olive oil quality parameters, such as acidity and polyphenol content. Further research is therefore needed to elucidate the effects of the disease on oil quality and to determine whether disease severity is associated with changes in these important quality attributes.

The results of the present study provide new insights into the effects of peacock eye disease severity and chemical control on olive yield and help, at least to some extent, address existing knowledge gaps in this area. Addressing these gaps may contribute to the development of more effective disease management strategies. Taken together, our findings suggest that, from a multi-season perspective, fungicide applications to suppress *V. oleaginea* should be maintained regardless of whether the current growing season is expected to be an ON or OFF year, provided that environmental conditions are conducive to disease development. Over the long term, sustained fungicide applications reduce disease-associated leaf loss and, consequently, help preserve and improve fruit yield. Conversely, discontinuing fungicide applications, even for a single growing season, may undermine the benefits accumulated through previous treatments, allowing disease-associated leaf loss to increase and fruit yield to decline to levels comparable to those observed in untreated trees.

## Author Contributions

YG Investigation, Writing - review & editing, DY Data curation, Writing - review & editing, Data analyses, AD Writing - review & editing, Data analyses, DS Conceptualization, Methodology, Software, Validation, Formal analysis, Investigation, Resources, Data curation, Writing - original draft, Writing - review & editing, Visualization, Supervision, Project administration, Funding acquisition and DE Conceptualization, Methodology, Software, Validation, Formal analysis, Investigation, Resources, Data curation, Writing - original draft, Writing - review & editing, Visualization, Supervision, Project administration, Funding acquisition.

## Declaration of generative AI use

During the preparation of this work, the authors used Gemini Notebook for language editing and text refinement. After using this tool, the authors reviewed and edited the content as needed and take full responsibility for the content of the published article.

## Data availability statement

The data that support the findings of this study are available from the corresponding author upon reasonable request.

## References

1. Agosteo, G. E. and Schena, L. 2023. Olive leaf spot caused by *Venturia oleaginea*: An updated review. Frontiers in Plant Science, 13, Article 1061136.

2. Almadi, L., Jarrar, S., Sbaihat, L., Issa, T., Tucci, M., Moretti, C., Buonaurio, R., & Famiani, F. (2024). No- or Low-Content Copper Compounds for Controlling *Venturia oleaginea*, the Causal Agent of Olive Leaf Spot Disease. Plants, 13(5), 600. 10.3390/plants13050600

3. Bianco, L., Alagna, F., Baldoni, L., Finnie, C., Svensson, B., & Perrotta, G. (2013). Proteome regulation during *Olea europaea* fruit development. PLoS ONE, 8(1), e53563. 10.1371/journal.pone.0053563

4. Brown, J. S., Whan, J. H., Kenny, M. K., & Merriman, P. R. (1995). The effect of coffee leaf rust on foliation and yield of coffee in Papua New Guinea. Crop Protection, 14(7), 589–592. 10.1016/0261-2194(95)00040-200040-2?utm_source=chatgpt.com)

5. Buonaurio, R., Almadi, L., Famiani, F., Moretti, C., Agosteo, G. E., & Schena, L. (2023). Olive leaf spot caused by Venturia oleaginea: An updated review. Frontiers in Plant Science, 13, 1061136. 10.3389/fpls.2022.1061136

6. Cherbiy-Hoffmann, S., Searles, P. S., Hall, A. J., & Rousseaux, M. C. (2015). Responses of olive tree yield determinants and components to shading during potentially critical phenological phases. Scientia Horticulturae, 184, 70–77.

7. Dag, A., Bustan, A., Avni, A., Lavee, S., & Riov, J. (2009). Fruit thinning using NAA shows potential for reducing biennial bearing of ‘Barnea’and ‘Picual’oil olive trees. Crop & pasture science, 60(12), 1124–1130.

8. Dag, A., Bustan, A., Avni, A., Tzipori, I., Lavee, S., & Riov, J. (2010). Timing of fruit removal affects concurrent vegetative growth and subsequent return bloom and yield in olive (*Olea europaea* L.). Scientia Horticulturae, 123(4), 469–472. 10.1016/j.scienta.2009.11.014

9. Dalla Lana, F., Paul, P. A., & Madden, L. V. (2018). Reverse modelling to estimate yield losses caused by crop diseases. Plant Pathology, 67, 1187–1195. 10.1111/ppa.12873

10. Food and Agriculture Organization of the United Nations (FAO). (2022). FAOSTAT: Crops and livestock products. https://www.fao.org/faostat/en/#data/QCL

11. Fernández, F. J., Ladux, J. L., Hammami, S. B. M., Rapoport, H. F., & Searles, P. S. (2018). Fruit, mesocarp, and endocarp responses to crop load and to different estimates of source:sink ratio in olive (cv. Arauco) at final harvest. Scientia Horticulturae, 234, 49–57. 10.1016/j.scienta.2018.02.016

12. Fraga, H., Moriondo, M., Leolini, L., & Santos, J. A. (2021). Mediterranean olive orchards under climate change: A review of future impacts and adaptation strategies. Agronomy, 11(1), 56. 10.3390/agronomy11010056

13. Gaunt, R. E. (1995). The relationship between plant disease severity and yield. Annual Review of Phytopathology, 33, 119–144. 10.1146/annurev.py.33.090195.001003

14. Gilat, Y., Ygzao, D., Shtienberg, D., Ezra, D., 2027a. Evaluation of the peacock eye disease management (PedMan) system in highly susceptible olive cultivar and using the system for addressing key biological questions. Submitted to Frontiers in Agronomy 10.64898/2026.06.02.729514

15. Gilat, Y., Ygzao, D., Shtienberg, D. and Ezra, D. (2027b). Expansion and comprehensive evaluation of the peacock eye disease management (PedMan) system across olive cultivars differing in susceptibility to *Venturia oleaginea*. Submitted to Frontiers in Agronomy.

16. Graniti, A. 1993. Olive scab: a review. EPPO Bull. 23: 377–384.

17. Gucci, R., Lodolini, E. M., and Rapoport, H. F. (2007). Productivity of olive trees with different water status and crop load. Journal of Horticultural Science & Biotechnology, 82(4), 648–656. 10.1080/14620316.2007.11512286

18. Gucci, R., Lodolini, E., and Rapoport, H. F. (2014). Olive fruit growth and productivity under different irrigation regimes and crop loads. Acta Horticulturae, 1057, 287–292. 10.17660/ActaHortic.2014.1057.32

19. Haim, D., Shalom, L., Simhon, Y., Shlizerman, L., Kamara, I., Morozov, M., Albacete, A., Rivero, R. M., & Sadka, A. (2021). Alternate bearing in fruit trees: Fruit presence induces polar auxin transport in citrus and olive stem and represses IAA release from the bud. Journal of Experimental Botany, 72(7), 2450–2462. 10.1093/jxb/eraa590

20. Issa, T., Almadi, L., Jarrar, S., Tucci, M., Buonaurio, R., & Famiani, F. (2019). Factors affecting *Venturia oleaginea* infections on olive and effects of the disease on floral biology. Phytopathologia Mediterranea, 58(2), 221–229. 10.14601/Phytopathol_Mediter-10610

21. James, W. C. (1974). Assessment of plant diseases and losses. Annual Review of Phytopathology, 12, 27–48. 10.1146/annurev.py.12.090174.000331

22. Laidig, F., Feike, T., Klocke, B., Macholdt, J., Miedaner, T., Rentel, D., & Piepho, H. P. (2022). Yield reduction due to diseases and lodging and impact of input intensity on yield in variety trials in five cereal crops. Euphytica, 218, Article 150. 10.1007/s10681-022-03094-w.

23. Lavee, S. (2015). Alternate bearing in olive initiated by abiotic induction leading to biotic responses. Advances in Horticultural Science, 29(4), 213–219. 10.13128/ahs-22742

24. Lavee, S., and Wodner, M. (2004). The effect of yield, harvest time and fruit size on the oil content in fruits of irrigated olive trees (*Olea europaea*), cvs. Barnea and Manzanillo. Scientia Horticulturae, 102, 267–277. 10.1016/S0304-4238(03)00100-6

25. López-Bernal, Á., Fernandes-Silva, A. A., Vega, V. A., Hidalgo, J. C., León, L., Testi, L., & Villalobos, F. J. (2021). A fruit growth approach to estimate oil content in olives. European Journal of Agronomy, 123, 126206. 10.1016/j.eja.2020.126206

26. MacDonald, A. J., Walter, M., Trought, M., Frampton, C. M., and Burnip, G. 2000. Survey of olive leaf spot in New Zealand. N. Z. Plant Prot. 53:126–132.

27. Martin, G.C., Sibbett, G.S., 2005. Botany of the olive, in: Sibbett, G.S., Ferguson, L. (Eds.), Olive Production Manual, second ed. University of California, Agriculture and Natural Resources, pp. 15–19.

28. Mungianu, M. P., Otgianu, L., Tolu, G., Garau, R., Prota, V. A., & Prota, U. (2002). Investigations on olive leaf spot in Sardinia. Acta Horticulturae, 586, 769–772. 10.17660/ActaHortic.2002.586.166

29. Nutter, F. W., Jr., Teng, P. S., & Shokes, F. M. (1991). Disease assessment terms and concepts. Plant Disease, 75(11), 1187–1188.

30. Rondanini, D. P., Castro, D. N., Searles, P. S., & Rousseaux, M. C. (2014). Contrasting patterns of fatty acid composition and oil accumulation during fruit growth in several olive varieties and locations in a non-Mediterranean region. European Journal of Agronomy, 52, 237–246. 10.1016/j.eja.2013.09.002

31. Rosati, A., Lodolini, E. M., & Famiani, F. (2023). From flower to fruit: Fruit growth and development in olive (*Olea europaea* L.)-A review. Frontiers in Plant Science, 14, 1276178. 10.3389/fpls.2023.1276178

32. Sanz-Cortés, F., Martínez-Calvo, J., Badenes, M. L., Bleiholder, H., Hack, H., Llácer, G., & Meier, U. (2002). Phenological growth stages of olive trees (*Olea europaea*). Annals of Applied Biology, 140(2), 151–157. 10.1111/j.1744-7348.2002.tb00167.x

33. Savary, S., and Willocquet, L. (2020). Modeling the impact of crop diseases on global food security. Annual Review of Phytopathology, 58, 313–34110.1146/annurev-phyto-010820-012856

34. Savary, S., Teng, P.S., Willocquet, L., & Nutter, F.W. Jr. (2006). Quantification and modeling of crop losses: A review of purposes. Annual Review of Phytopathology 44: 89–112. 10.1146/annurev.phyto.44.070505.143342

35. Shtienberg, D. (1993). Effects of Alternaria macrospora on the yield components of Pima cotton in Israel. Plant Pathology, 42, 701–706. 10.1111/j.1365-3059.1993.tb01555.x

36. Stevenson, K. L., & Bowen, K. L. (2017). Chapter 27: Modeling yield loss. In Exercises in Plant Disease Epidemiology (2nd ed., pp. 209–214). American Phytopathological Society. 10.1094/9780890544426.027

37. Trentacoste, E. R., Puertas, C. M., and Sadras, V. O. (2010). Effect of fruit load on oil yield components and dynamics of fruit growth and oil accumulation in olive (*Olea europaea* L.). European Journal of Agronomy, 32(4), 249–254. 10.1016/j.eja.2010.01.002

38. Trentacoste, E. R., Puertas, C. M., & Sadras, V. O. (2012). Modelling the intraspecific variation in the dynamics of fruit growth, oil and water concentration in olive (*Olea europaea* L.). European Journal of Agronomy, 38, 83–93. 10.1016/j.eja.2012.01.001

39. Wechsler, T., Bakhshian, O., Engelen, C., Dag, A., Ben-Ari, G., & Samach, A. (2022). Determining reproductive parameters, which contribute to variation in yield of olive trees from different cultivars, irrigation regimes, age and location. Plants, 11(18), 2414. 10.3390/plants11182414

40. Waggoner, P. E., & Berger, R. D. (1987). Defoliation, disease, and growth. . Phytopathology 77: 393–398.

41. Wilson, E. E. and Miller, H. N. (1949) Olive leaf spot and its control with fungicides. Hilgardia 19: 1–24.

42. Yang, X. B., Tschanz, A. T., Dowler, W. M., & Wang, T. C. (1991). Development of yield loss models in relation to reductions of components of soybean infected with *Phakopsora pachyrhizi*. Phytopathology, 81, 1420–1426. 10.1094/Phyto-81-1420

43. Ygzao, D., Gilat, Y., Shtienberg, D., Ezra, D., 2026a. Why peacock eye severity varies with olive tree orientation: Defining criteria to predict infection events. Plant Dis., in press.

44. Ygzao, D., Shtienberg, D., and Ezra, D. 2026b. Optimizing fungicide application timing to control olive Peacock Eye disease: Impact on current and succeeding growing seasons. Plant Dis. 110:327–337.

45. Ygzao, D., Shulhani, R., Shtienberg, D., and Ezra, D. 2026c. *Venturia oleaginea*, the causal agent of Peacock Eye disease in olive, maintains monocyclic and polyetic characteristics in a Mediterranean climate. Plant Dis. 110-338-346.

46. Zipori, I., Bustan, A., Kerem, Z., & Dag, A. (2016). Olive paste oil content on a dry weight basis (OPDW): an indicator for optimal harvesting time in modern olive orchards. Grasas y Aceites, 67(2), e137. 10.3989/gya.0764152

